# Interferon γ activated MSC delay acute GVHD through myeloid cell reprogramming and target tissue suppression in vivo

**DOI:** 10.64898/2026.12.18.775005

**Authors:** Swathi Shrihari, Aruna Venkatesh, Mojtaba Bakhitari, Chenbin Huang, Ian Moore, Manoj Bhasin, Massimo Dominici, Elisabetta M. Foppiani, Edwin M. Horwitz

**Affiliations:** Alfac Cancer & Blood Disease Center Children’s Healthcare of Atlanta, Atlanta GA; Department of Pediatrics, Emory University School of Medicine, Atlanta, GA; Department of Bioinformatics, Georgia Tech, Atlanta GA; Department of Computer Science, Emory University, Atlanta, USA; Emory National Biomedical Research Center, Atlanta, GA; Laboratory of Cellular Therapy, Division of Oncology, Department of Medical and Surgical Sciences for Children & Adults, University-Hospital of Modena and Reggio Emilia, Modena, Italy

## Abstract

Graft-versus-host disease (GVHD) is a major complication of allogenic hematopoietic transplantation (HCT) primarily caused by dysregulated, hyperactivated donor T cells. Mesenchymal stromal cells (MSCs) are known to suppress immune responses and reduce inflammation. Activating MSCs with interferon γ (γMSCs) enhances their immunosuppressive potential; however, the *in vivo* mechanisms behind this effect are not well understood. γMSCs infused on day +1 after HCT in a fully MHC-mismatched murine model exhibited no effect on donor T cell proliferation and did not alter T cell differentiation; yet they significantly reduced intestinal tissue injury and improved GVHD outcomes. To link these findings, we performed a single-cell transcriptomic profiling of secondary lymphoid (SLO) and target organs. In the Peyer patches, γMSCs suppressed the expression of interferon-responsive genes in epithelial cells, particularly suppressing both the gene expression shared between type I and type II interferon signaling and gene expression uniquely expressed by type II interferon signaling, suggesting γMSCs play a role in modulating the interferon-associated inflammatory response. In the colon, γMSCs reprogrammed myeloid cells toward a suppressive/tolerogenic phenotype, which was marked by an increased anti-inflammatory signaling and autocrine myeloid signaling. While we cannot exclude a direct effect of γMSCs on T cell activation, these findings indicate that γMSCs attenuate GVHD, at least in part, modulating the endothelial and myeloid compartments in both lymphoid and target tissues. This reveals a long-term, indirect mode of immune regulation, highlighting the potential to improve γMSCs-based cellular therapy for GVHD and other immune-mediated conditions.

## Introduction

Graft-versus-host disease (GVHD) remains a major complication of hematopoietic cell transplantation (HCT) and a principal source of regimen-related morbidity and mortality^1,2^ Glucocorticoids are widely considered first-line therapy; however, nearly 40% of patients develop steroid-refractory GVHD. Moreover, steroids inhibit repair of injured tissues^3^. The most commonly used second-line therapy is ruxolitinib^4^, a JAK1/2 inhibitor that is only available orally and may suppress hematopoiesis as well as increase the risk of bleeding or thrombosis^5^. We currently lack an established third-line therapy available for patients who either fail to respond or cannot tolerate ruxolitinib. Thus, different therapeutic approaches that mitigate the risk of GVHD by efficiently controlling alloreactive T cell responses and promoting tissue repair with minimal risk would be a major advance in HCT^6,7^.

Mesenchymal stromal cells (MSCs) have emerged as a promising cell therapy for a diverse array of immune-mediated diseases due to their outstanding safety profile and potent immunomodulatory properties. MSC clinical trials have shown efficacy in the treatment of osteoarthritis^8^, multiple sclerosis^9^, systemic sclerosis^10^, Crohn’s disease^11^ and GVHD^12,13^. On December 2024, the FDA-approved the first MSC therapy, remestemcell-L-rknd (Ryoncil) was approved for steroid refractory acute GVHD in pediatric patients aged two months and older^14^. MSC suppress pathologic immune responses^15^ while promoting immune tolerance and facilitating tissue repair^16^. Mechanistically, MSC suppresses the T and B cell proliferation [17, 18] and promotes T regulatory cell differentiation^19,20^ polarize macrophages toward an anti-inflammatory M2 phenotype^21,22^, and induce tolerogenic DCs^23^. However, a specific mechanism linked to a clinical indication has yet to be described. Moreover, ex vivo activation of MSCs with interferon γ (γMSCs) enhances their immunosuppressive potential^24,25^. Nonetheless, the only clinical experience of γMSC is limited, primarily consisting of a pilot trial involving local injection into parotid glands as treatment for xerostomia following head/neck radiation^26^ as well as intravenous infusion used as cell therapy for asthma^27^.

Our work focuses on using γMSC as GVHD prophylaxis after HCT. We have previously demonstrated that γMSC traffic to the gut and gut-associated lymphoid tissue when infused on day +1 after HCT^28^. Given the established paradigm that MSCs act primarily by suppressing T cell proliferation, we hypothesized that γMSC would similarly limit alloreactive T cell expansion *in vivo*. However, we found that γMSC had no effect on T cell proliferation and did not affect differentiation, despite significantly reducing GVHD severity. This indicates that the suppression of T cell proliferation resulting in a diminished population of alloreactive effector cells is not the primary mechanism of protection in this model. Using single-cell RNA sequencing, we identified a γMSC-induced network of cellular interactions involved in the inflammatory signaling pathway in epithelial cells in Peyer’s patches, suggesting the suppression of interferon-associated inflammatory signaling as a novel mechanism of immune modulation after HCT. Additionally, myeloid cells within the colon, a classic GVHD target organ, maintains a suppressive/tolerogenic phenotype, offering an underlying mechanism for the persistence of γMSC effects long after the infused cells have been cleared. Finally, by using CCR7-deficient donor T cells, we demonstrate that this protective program depends on T cell trafficking through secondary lymphoid organs, where they colocalize with γMSCs at the time the donor T cells first encounter host antigen presenting cells.

## Materials and methods

### Animals

C57BL/6 and BALB/c mice were purchased from The Jackson Laboratory (Bar Harbor, ME) and maintained under specific pathogen-free conditions in our animal research facility. The Institutional Animal Care and Use Committee at Emory University School of Medicine approved all animal studies.

### MSC culture expansion

Human MSCs were isolated from the residua of clinical bone marrow harvest bags as previously described^29^ under an exemption approved by the Emory University Institutional Review Board. MSCs were cultured with αMEM medium (Gibco – ThermoFisher Scientific, 12561072) supplemented with 0.2% heparin (Sigma - Aldrich, H3149-50KU), 5% human platelet lysate (Stemcell Technologies, 06962), 1% L-glutamine (Corning 25-005-CI), and 1% penicillin-streptomycin (Life Technologies 15070063) and seeded at a density of 5,000 cells/cm². MSC cultures were passaged and reseeded when they reached approximately 80% confluence. IFNγ-activated MSCs (γMSCs) were prepared by culturing MSCs for 48 hours in complete medium containing 25 ng/ml (500 U/ml) recombinant human IFNγ (R&D Systems, 285-IF-100/CF).

### Preparation of murine hematopoietic cell graft

Bone marrow was isolated by perfusing the femora and tibiae of donor mice with HBSS supplemented with 3% FBS and 10 mM EDTA. The cell suspension was filtered through a 70 μm strainer prior to the T cell depletion by a MagniSort Mouse CD3 positive selection Kit (Thermo Fisher 8802684074) according to the manufacturer’s protocol. Splenocytes were isolated by dissecting spleens and mechanically homogenizing them in HBSS supplemented with 2% FBS and 1 mM EDTA. The cell suspension was then filtered (40 µm strainer), centrifuged at 300 × g for 5 minutes, and resuspended in ACK Red Blood Cell Lysing buffer (Gibco, A10492-01) for 5 minutes. Cells were then rinsed in PBS, filtered, and centrifuged at 300 × g for 5 minutes. T cells were isolated using the EasySep Mouse T Cell Isolation Kit (StemCell Technologies, 19851A). Bone marrow cells and isolated splenic T cells were combined in PBS and immediately injected into recipient mice (200 µl aliquots; 5×10^6^ bone marrow cells and 10^6^ splenic T cells per mouse).

### Hematopoietic cell transplantation (HCT) model and γMSC infusion

C57BL/6 (500 cGy x 2, ≥4 hours apart) or BALB/c mice (400 cGy x 2, ≥4 hours apart) were irradiated by an X-ray irradiator (X-RAD320) 24 hours before transplantation. Following irradiation, mice were intravenously (IV) infused with allogenic or syngenic HCT grafts. Approximately 24 hours after HCT, mice were administered an IV of 10^6^ γMSCs. Animals were then observed for clinical signs of GVHD^30^ or euthanized for further tissue analyses.

### Statistical Analyses

Survival curves were constructed utilizing the Kaplan-Meier method and assessed for statistical significance by log-rank testing. Post hoc pairwise tests were calculated and evaluated for significant log-rank tests for more than two study groups, with Bonferroni correction applied. Data were evaluated for statistical significance using a two-way ANOVA followed by Šídák’s multiple-comparisons test or the Student t-test. Analyses were conducted using Prism, version 10.4.1 (GraphPad Software, Inc., San Diego, CA).

## Results

### *γMSCs* reduce intestinal immune mediated tissue injury

Using our established fully MHC mismatched model (B6→BALB/c)^28^, we intravenously infused 10^6^ human γMSC or buffer alone (controls) into recipients on day +1 after HCT. Control mice developed GVHD rapidly (median GVHD-free survival, 12 days), while treated mice showed a slower onset of GVHD (median, 24 days, P<0.0001, Fig 1A). Clinical scores showed a rapid rise amongst control mice, while γMSC treated mice exhibited a plateau from days 7-14 before resuming a gradual rise, a pattern consistent with our prior report^28^ and supporting the reproducibility of this model (Fig 1B).

**Figure 1.**
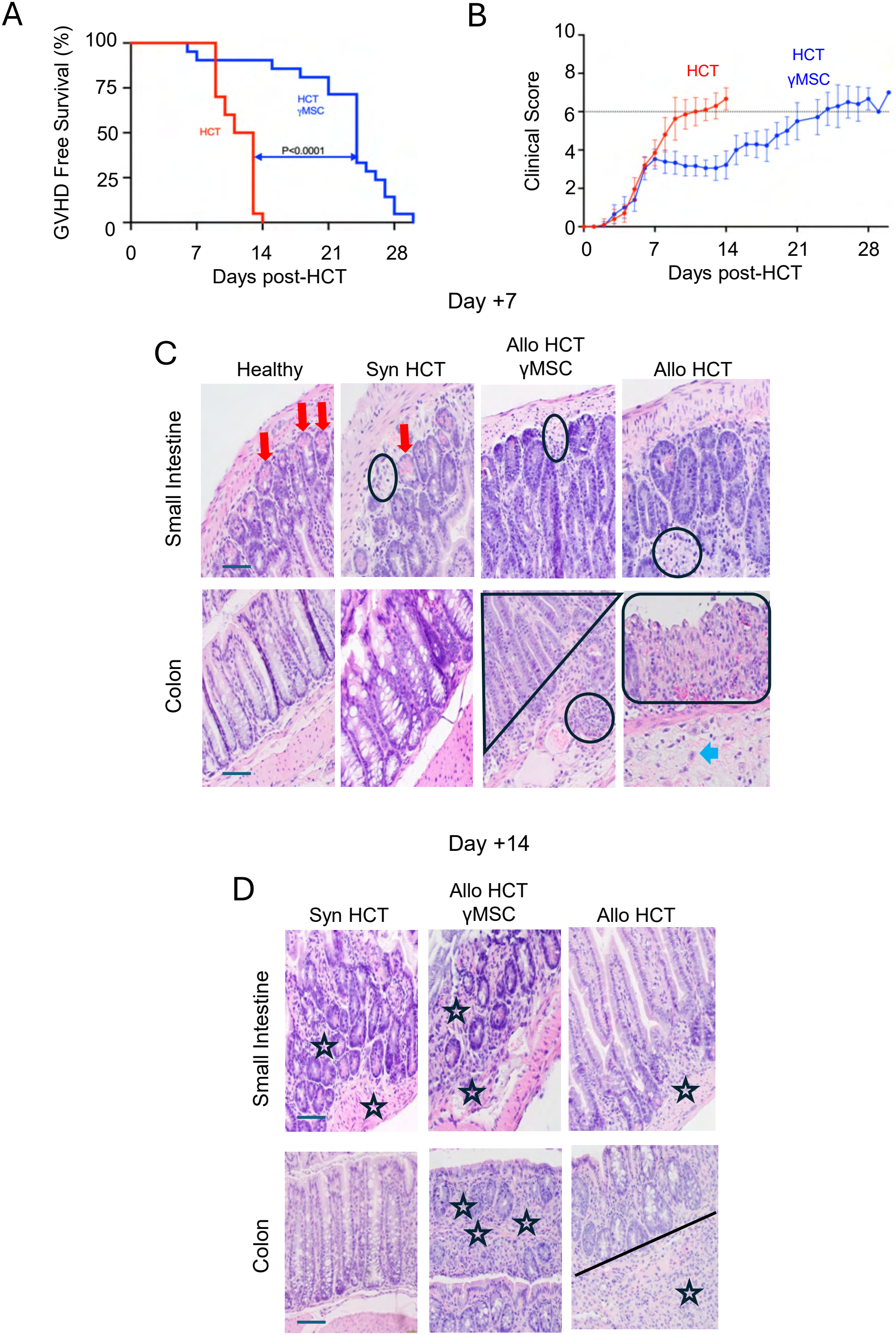
Histological characterization of target organs after allogenic HCT with γMSCs infusion. **A.** Balbc or B6 recipients were lethally irradiated and then administered 5 × 10^6^ BM cells from WT B6 donors with 1 × 10^6^ T cells from WT B6 day 0. GVHD-free survival of mice infused with γMSCs at D+1 post-transplant. A cohort of control mice were transplanted without receiving a γMSC infusion (HCT). Syngeneic transplanted mice maintained 100% GVHD-free survival. (n = 20 mice/group). Data are representative of three independent experiments. The red line represents the HCT group, and the blue line represents the HCT γMSC group **B.** The clinical GVHD score, measured daily, for each cohort of mice. Syngeneic transplanted mice did not register a GVHD score. The first day of a score ≥6 was defined as the onset of GVHD (dotted line). (n = 20 mice/group). Data are representative of three independent experiments. The red line represents HCT group, and the blue line represents the HCT γMSC group. Survival curve analysis by the log-rank (Mantel-Cox) test **C.** Hematoxylin and eosin (H&E) staining of small bowel and colon tissue on day +7 post-HCT, scale bar = 40 um (n = 4 mice/group). Data are representative of two independent experiments D. Hematoxylin and eosin (H&E) staining of small bowel and colon tissue on day + 14 post-HCT, scale bar = 40 um (n = 4 mice/group). Data are representative of two independent experiments

To visualize the extent of target tissue injury, we harvested small bowel, colon, and liver from control mice with severe GVHD and minimally affected γMSC infused mice (score ≤3) for histologic analysis. For comparison, we prepared tissue sections from mice that underwent syngeneic HCT to show the effect of the irradiation without alloimmune injury and healthy, untreated mice. The pathologist was blinded to the treatment groups of animals. The images (Fig 1C, D) are arranged from least severe pathology (left) to the greatest injury (right). This sequence illustrates that in all cases, the γMSC treated mice showed qualitatively similar histopathology to that of controls; however, the disruption of normal tissue architecture was conspicuously less severe, representing the diminished immune attack. On day +7 (Fig 1C), both the small intestine and colon showed a loss of crypts and pronounced disruption of the mucosal epithelium. The resident structures were effaced and replaced by mixed inflammation and fibrosis characterized by proliferating fibroblasts (circles). The colon showed loss of crypts (triangle and square) and mucosal epithelium, leaving a denuded mucosal surface. The villi are blunted and fused, and the lamina propria is replaced with fibrosis and accumulation of edema. Less severely affected areas manifest as an “increased spacing” between and around crypts, which will lead to loss of crypt epithelium and further replacement by fibroblasts. Mice transplanted with a syngeneic graft demonstrated intact villi with little or no crypt loss, limited inflammatory cell infiltration, limited fibrosis, and overall well-preserved intestinal architecture.

At Day +14, we observed more pronounced severity of pathology on histologic evaluation, but the control mice were still more severely affected than the γMSC treated mice. (Fig 1D). Notably, the replacement of crypts by fibrosis is especially prominent (stars). Overall, in comparison with syngeneic recipients, it indicates that the observed injury is predominantly alloimmune rather than conditioning-related, and the action of γMSC appears to dampen the veracity of the immune injury, GVHD. Interestingly, we did not observe any pathology in the liver at either time point (Supp. Fig 1A, B).

### *γ*MSCs do not alter T cell proliferation or differentiation in vivo early after HCT

The most widely described mechanism of γMSC associated immune modulation is suppression of T cell proliferation. However, this activity has been characterized primarily *in vitro* over culture periods of ≥4 days, with limited *in vivo* data^31,32^

We transplanted mice with a graft that included CellTrace Violet (CTV) labeled T cells and infused γMSC on day +1. Because >80% of T cells in young mice show naive surface markers (Supp 2) we did not fractionate the T cell graft prior to labeling. Splenic T cells were collected on Day +3, a time point where adoptively transferred T cells have homed to SLO and alloreactive T cells have responded but not yet egressed^33^. Flow cytometric analysis of CTV+ T cells showed robust proliferation in controls (Fig 2A); T cells from the γMSC treated mice showed a similar profile. The most prolific cell population (far left of the histogram) appeared modestly reduced in γMSC treated mice; however, the fraction and absolute number of nondivided cells did not significantly differ between groups, suggesting that all alloreactive T cells had responded in the γMSC treated mice. Consistent with these observations, quantification of the proliferation index revealed no significant difference between the two groups (Fig 2B). Furthermore, there was no difference in the magnitude of suppression between CD4⁺ and CD8⁺ T-cell populations between the two groups.

**Figure 2.**
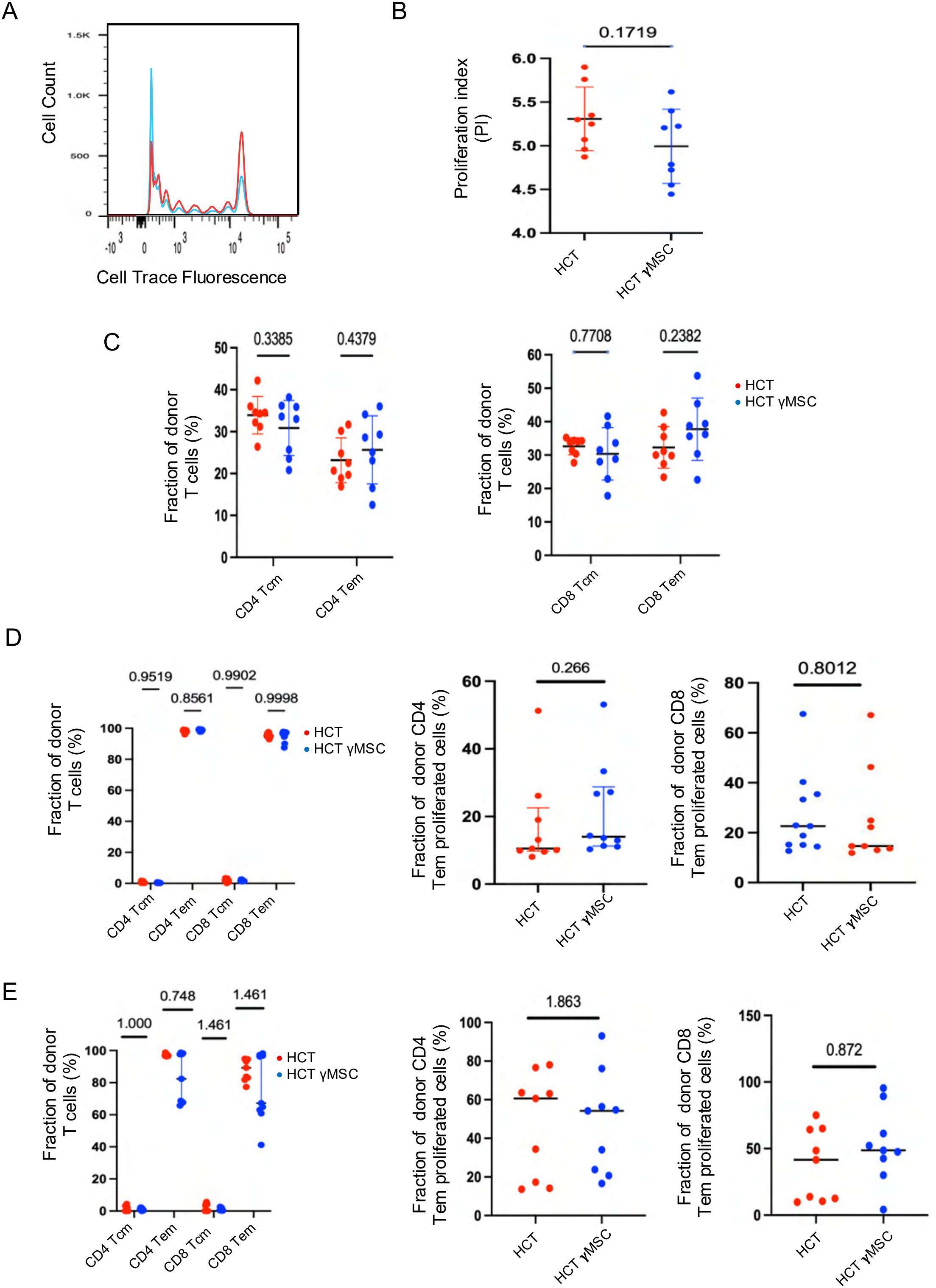
T cell proliferation and differentiation at different time points after allogenic HCT with γMSCs infusion. A. Representative of histograms of CTV proliferation analysis of donor T cells isolated from spleen at D+3 post-HCT with and without **γ**MSCs infusion B. Proliferation index (n = 8 mice/group). Data are representative of three independent experiments. Data are presented as mean ± SD. Student t-test, P ≤ 0.05) C. Memory phenotype of donor CD4⁺ and CD8⁺ T cells isolated from spleen at D+3 post-HCT with and without **γ**MSCs infusion. (n = 8 mice/group). Each dot represents an individual mouse. Blue dots represent the HCT **γ**MSC group, and red dots represent the HCT group. Data are representative of two independent experiments and are presented as mean ± SD. Data tested using two-way ANOVA followed by Šídák’s multiple comparisons test (P ≤ 0.05) D. Memory phenotype and proliferation analysis of donor CD4⁺ and CD8⁺ memory T cells from liver tissue at D+7 post-HCT with and without **γ**MSC infusion. (n = 9-12 mice/group). Each dot represents an individual mouse. Blue dots represent the HCT **γ**MSC group, and red dots represent the HCT group. Data are representative of three independent experiments. Data tested using two-way ANOVA followed by Šídák’s multiple comparisons test for memory phenotype analysis are presented as mean ± SD (P ≤ 0.05). Proliferation analysis data tested using a two-tailed Mann–Whitney U test, with Bonferroni correction. Data are presented as medians with interquartile range. P_adj_ value shown in graph. E. Memory phenotype and proliferation analysis of donor CD4⁺ and CD8⁺ memory T cells from colon tissue at D+7 post-HCT with and without **γ**MSC infusion. (n = 8 mice/group). Each dot represents an individual mouse. Blue dots represent the HCT **γ**MSC group, and red dots represent the HCT group. Data are representative of two independent experiments. The memory phenotype was compared and evaluated by comparing the Tcm and Tem within CD4+ and CD+ T cells separately between two groups. Data tested using a two-tailed Mann–Whitney U test, with Bonferroni correction. Data are presented as medians with interquartile range. P_adj_ value shown in graph.

In recipients of a syngeneic graft, proliferation was minimal with no difference between the groups, suggesting that *γMSC*s have no effect on homeostatic T cell proliferation (Supp 3). Moreover, the distribution of T cell subsets was not different between the two groups in the spleen at D3 post-HCT (Fig 2C). Thus, γMSC do not seem to suppress T cell proliferation or differentiation in the spleen and presumably all secondary lymphoid organs.

We next assessed adoptively transferred T cells (CD3+ H2K^b^+) isolated from colon and liver on days 7 and 14. The proliferation and distribution of donor T cell subsets were similar between the controls and γMSC treated mice in both colon and liver (Fig 2D, 2E, Supp 4). Cells with an effector memory phenotype predominated among both the CD4+ and CD8^+^ populations in both tissues. Together, these data indicate that *γMSC*s have no effect on proliferation or differentiation of donor T cells, despite significantly reducing alloimmune tissue injury early after HCT.

### Transcriptomics predict γMSC induced diminished inflammation in Peyer’s Patches

Given that we did not find a difference in alloreactive T cell proliferation or differentiation in SLO and target organs, we sought to identify novel activities and mechanisms by unsupervised analysis of the transcriptome. BALB/c mice were transplanted with a B6 hematopoietic graft followed by infusion of human *γMSC*s, as depicted in Fig. 3A. Peyer’s patches (PP) were collected on Day 3 for scRNA seq to capture the early immune response in a key SLO, and colon and liver, two classic acute GVHD target tissues, were collected on Day 10.

**Figure 3.**
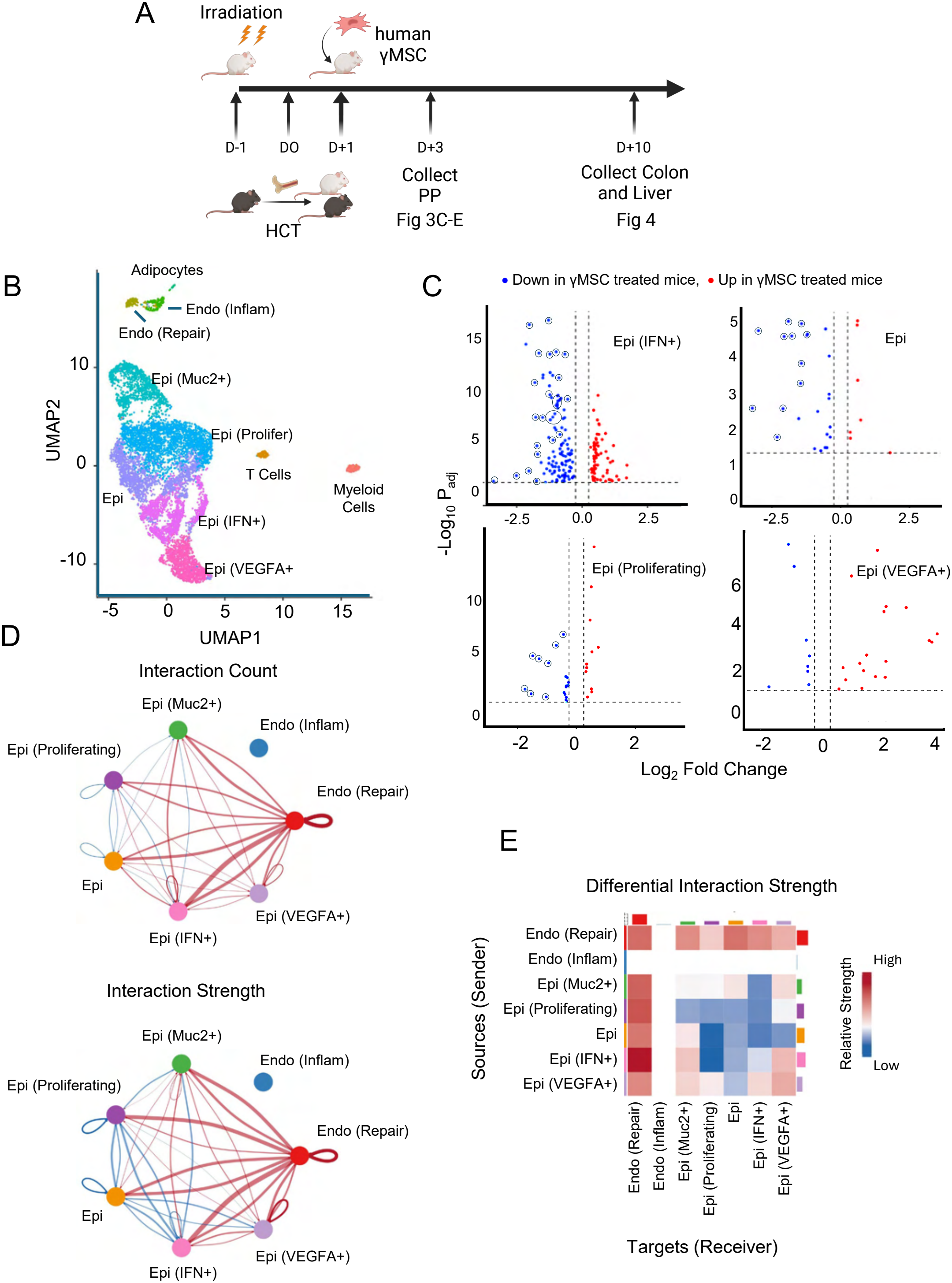
Single-cell RNA sequence analysis of Peyer Patch. Balbc were lethally irradiated and then administered 5 × 10^6^ BM cells and 1 × 10^6^ T cells from WT B6 donors at day 0. At D+1 post-HCT, **γ**MSCs were infused. Recipient mice were anesthetized, and the Peyer patch was collected at D+3 post-HCT A. Schematic representation of the mouse model B. Uniform Manifold Approximation and Projection (UMAP) embedding of the entire dataset consisting of cells from both Peyer Patch and colon (Cells isolated from colon at D10 post-HCT consist of myeloid cells, T cells, and adipocytes, while epithelial cells are contributed by both PP at D3 post-HCT and colon at D10 post-HCT). C. Volcano plot. Differentially expressed genes in different cell types in Peyer patches. The blue dot indicates genes that are downregulated in **γ**MSCs infused mice, and the red dot indicates genes that are upregulated in **γ**MSCs infused mice. The circled dot plot indicates IFN genes (P values were adjusted for multiple testing with the Bonferroni method across all genes). Genes with Bonferroni-adjusted P < 0.05 and |log2FC| | ≥ 0.25 were considered differentially expressed, as marked by the dashed lines in the volcano plots. D. Cell-cell interaction network of interaction counts and strength among different cell types in Peyer patches. The thickness of the connecting line represents the number of significant ligand-receptor interactions E. Heatmap showing differential number of interactions and interaction strength in different cell types in Peyer patches

Uniform Manifold Approximation and Projection (UMAP) (Fig 3B) of the combined colon and PP datasets identified 18 transcriptionally distinct clusters, annotated by marker gene expression (Sup Fig 5). We identified different cell types observed in the PP and colon, namely myeloid cells, T cells, and adipocytes, which are mainly from colon samples at D10 post-HCT, while epithelial cells and endothelial cells are contributed by both PP at D3 post-HCT and colon at D10 post-HCT. Endothelial and epithelial cells were the most abundant populations in PP; as expected after lethal irradiation, T cells and myeloid populations were limited in number, and their subtypes could not be really distinguished, and hematopoietic cells recovered were derived primarily from colon.

Focusing solely on the PP transcriptome, differential gene expression of the epithelial cell populations revealed a pattern of repression of interferon responsive genes, including *Ifitm3*, *Irf7, Ifi27, Isg15, Ifi27l2b, Ifi44, and Ifit,* in γMSC treated animals (Fig 3C, Supp Fig 6). Because interferon in early post-HCT PP is induced by irradiation and by microbial translocation due to the damage in the gut epithelial barrier. This causes the tissue damage and innate immune activation, and these data could suggest γMSC dampen interferon response and quell local inflammation^34^.

Further looking into the ISG, the relative contributions of the type I vs. type II IFN signaling response, both gene expressions shared between the type I and type II IFN responses, and gene expressions solely in type II IFN were suppressed in γMSC treated animals, suggesting γMSC modulate both type I and type II IFN responses with a preferential effect on the type II IFN inflammatory signaling response (Sup Fig 7). Further in vivo experiments are required to distinguish the relative contribution of type I and type II interferon responses.

We sought to determine the impact of γMSC on cell-cell crosstalk after disruption by the conditioning regimen and alloimmune injury. Among the key cells, we found an increased quantity of signaling and signaling strength between reparative endothelial cells and all other cells in the γMSC treated mice (Figure 3D). Other cell-cell communications seem to be reduced in the treated mice. Differential interaction strength analysis, which distinguishes baseline signaling from specific signaling that is driving the cellular response to γMSC, identified reparative endothelial cells as both the dominant signal sender and receiver (Fig 3E).

### Transcriptomics predicts *γMSCs* modulate T cell responses in the colon via reprogramming of myeloid cells

On Day 10 post-transplantation, we collected colon and liver from control mice with active clinical manifestations of acute GVHD (clinical score ≥6) and diarrhea from γMSC treated mice, which remained clinically well (clinical score ≤3) at the time of tissue collection (Fig 1A).

In the colon, total interaction counts were similar between groups (Fig 4A, left), but the γMSCs group showed substantially stronger signaling strength (Fig 4A, middle), most notably between myeloid cells (>90% macrophages) and T cells (Fig 4A, right). The macrophage population in the γMSC treated group sent more and stronger signals to T cells, consistent with a shift towards myeloid-driven regulation of the reduced T cell responses in situ. Moreover, myeloid cells show autocrine signaling, suggesting a feedforward loop that could sustain this phenotype after γMSC have been cleared. The feedforward loop may underlie the observation that γMSC effects persist longer than viable cells reside in the tissue.

**Figure 4.**
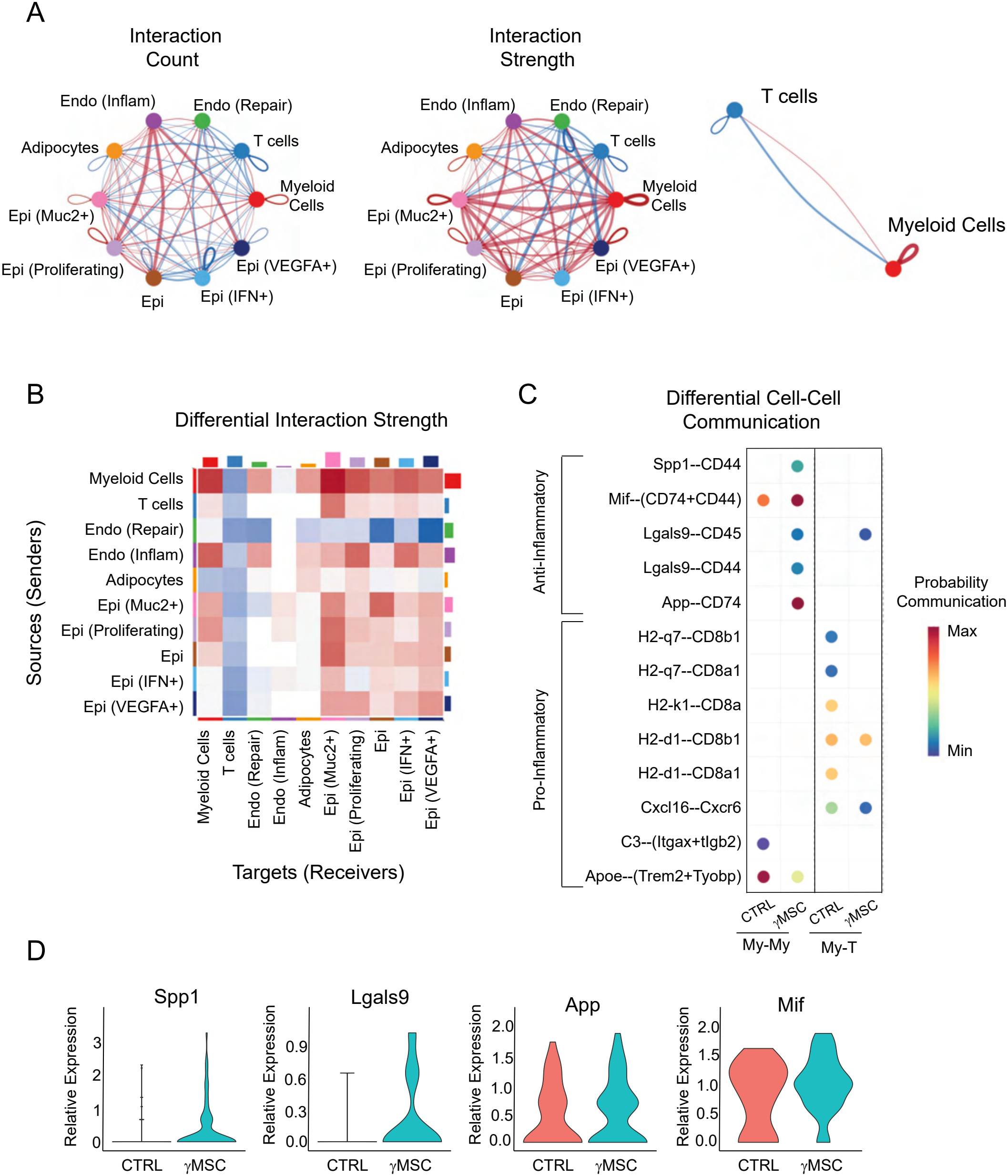
Single-cell RNA sequence analysis of colon. Balbc were lethally irradiated and then administered 5 × 10^6^ BM cells and 1 × 10^6^ T cells from WT B6 donors at day 0. At D+1 post-HCT, **γ**MSCs were infused. Recipient mice were anesthetized, and the liver and colon were collected at D+10 post-HCT A. Cell-cell interaction network of interaction counts and strength among different cell types in the colon. The thickness of the connecting line represents the number of significant ligand-receptor interactions B. Heatmap showing differential number of interactions and interaction strength in different cell types in colon C. Bubble plot displaying the differential cell-cell communication between myeloid cells and myeloid cells and myeloid cells to T cells with respect to different ligand-receptor pairs (P<0.01) D. The violin plot showing expression levels of Spp1, Lgals9, App and Mif in myeloid cells clusters in the colon (adj. p values are > 0.05, not statically significant).

The differential interaction strength heatmap shows myeloid cells as the principal signal sender throughout the microenvironment in the γMSC treated mice (Fig 4B), with strong myeloid-myeloid interactions consistent with autocrine signaling. T cells seem to receive fewer signals from all other cell populations, including other T cells. Given that we measure transcriptional responses, these data are consistent with hyporesponsive local T cells at this time.

We subsequently investigated cell-to-cell communication via specific ligand-receptor pairs (in silico analysis), focusing on myeloid-to-myeloid autocrine signaling and myeloid-to-T cell signaling (Fig 4C). Among predicted interactions reaching statistical significance (P<0.01), we observed a striking pattern: anti-inflammatory communications were upregulated and pro-inflammatory communications were downregulated in γMSC treated mice.

Of the four ligands inducing anti-inflammatory signaling, Spp1 and Lsgal9, we observed no differences between the two groups (Fig 4D). Spp1^35,36^ and Lsgal9^37^ are known to induce their own expression in target cells, speculating that these ligand-receptor interactions could sustain immunosuppressive myeloid programming after *γMSCs* wane. In the absence of γMSC signaling, the immunosuppressive effect gradually attenuates over time, permitting eventual recovery of T cell activity. Nonetheless, the functional significance of these interactions requires further testing and validation of these findings.

### γMSC do not modulate the immune milieu of the liver

Cell-to-cell communication via specific ligand-receptor pairs revealed predictions of varied interactions among different myeloid cell populations and T cells that are associated with both pro-inflammatory and anti-inflammatory responses. Consistent with these findings, both control and γMSC treated animals had limited significantly enriched pathways, while DEG analysis revealed subtle, predominantly cell-type-specific changes rather than broad transcriptional shifts, complicating the identification of inflammatory patterns. As an immunologically privileged organ capable of suppressing or tolerating immune responses^38,39^, the liver’s relative resistance to immune injury is consistent with our histologic findings (Supp Fig 1) and with its status as the least commonly affected of the classic GVHD target organs. The minimal tissue damage observed, together with the broad cell-type-specific substantial transcriptional changes in γMSC treated animals, suggests that γMSC do not modulate major changes in the immune microenvironment without active inflammation.

### CCR7-dependent T cell trafficking is required for effective γMSC prophylaxis of GVHD

Given the (i) preferential localization of γMSCs to secondary lymphoid tissues after infusion^24^ and their (ii) ability to not suppress early alloreactive T-cell responses and delay GVHD (Fig 1B, 2A, 2B) in conjunction with (iii) the potent γMSC-associated myeloid-mediated immunosuppression in a target tissue (Fig 4), we investigated whether γMSC-T cell interactions within SLO are required for GVHD protection. CCR7 directs trafficking of naïve T cells to SLOs^40^; CCR7 knockout (CCR7 KO) abrogates such T cell trafficking and delays GVHD, dependent on the disparity of the major histocompatibility complex (MHC) between donor and recipient^41^. This provides an ideal model to determine the importance of γMSC-T cell colocalization in SLO.

Lethally irradiated Balb/c mice underwent allo-HCT with healthy or CCR7 KO donor T cells (B6 background), with or without administration of human γMSCs on day +1. Recipients of healthy T cells exhibited a median onset of GVHD at 13 days compared to 27 days in γMSC treated mice (P=0.0002), validating the potency of these γMSC. Recipients of CCR7 KO T cells showed delayed GVHD onset (median, 26 days), as expected (Figure 5A, 5B). Importantly, treatment with γMSC did not prolong the onset of GVHD (median, 26 days, P=0.6438).

**Figure 5.**
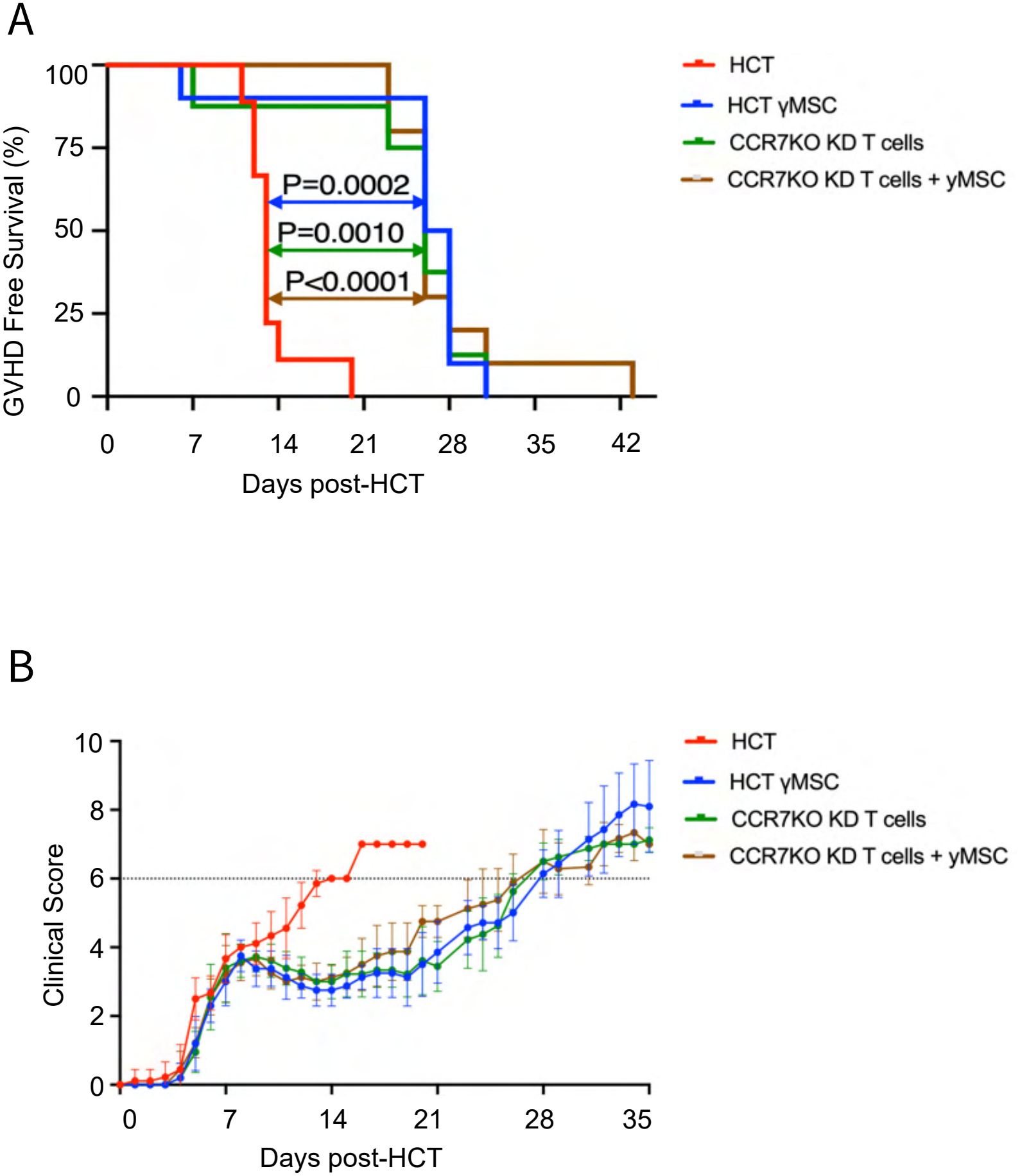
Survival and GVHD scores of animals receiving BM plus WT T cells or BM plus T cells from CCR7KO donors with or without γMSCs infusion. Balbc and BL6 were lethally irradiated and then administered 5 × 10^6^ BM cells and 1 × 10^6^ T cells from WT B6 donors or BL6 CCR7KO T cell donors at day 0. At D+1 post-HCT, **γ**MSCs were infused A. GVHD-free survival of mice infused with γMSCs. A cohort of control mice were transplanted without receiving a γMSC infusion (HCT). Syngeneic transplanted mice maintained 100% GVHD-free survival (data not shown). (n = 9-10 mice/group). Data are representative of three independent experiments. The red line represents the HCT group, the blue line represents the HCT γMSC group, the brown line represents the CCR7 KD T cells, and the green line represents the CCR7 KD T cells+ γMSC B. The clinical GVHD score, measured daily, for each cohort of mice. Syngeneic transplanted mice do not have a GVHD score. The first day of a score ≥6 was defined as the onset of GVHD (dotted line). (n = 9-10 mice/group). Data are representative of three independent experiments. The red line represents the HCT group, the blue line represents the HCT γMSC group, the brown line represents the CCR7 KD T cells, and the green line represents the CCR7 KD T cells+ γMSC. Survival curves were compared using the Log-rank (Mantel-Cox) test, followed by pairwise comparisons with Bonferroni correction. Raw p-values are reported in the graph. The Bonferroni correction significant threshold is P < 0.0083.

To verify that these results were not due to an unrelated defect of CCR7 KO T cells, we assessed their function directly. CCR7 deficiency did not eliminate the capacity of T cells to be activated with CD3/CD28 beads and secrete inflammatory cytokines compared to healthy T cells. In some cases, there are more than controls (Supp Fig 8). Additionally, γMSC migrated in vitro toward CCR7 KO T cell conditioned media similarly to healthy T cell conditioned media, indicating intact γMSC chemotaxis (Supp Fig 9). Finally, CCR7 KO T cell proliferation was suppressed by γMSC similar to healthy T cells (Supp Fig 10). These data confirm that CCR7 KO T cells retain functional capacities equivalent to healthy T cells except those conferred by CCR7 expression, supporting a model in which γMSC-mediated GVHD prophylaxis requires CCR7-dependent T cell trafficking, presumably to SLO.

## Discussion

Our data provide three salient advances in our understanding of the γMSC mechanism of GVHD prophylaxis. First, γMSC suppresses the interferon inflammatory program in PPs and presumably other gut-associated lymphoid tissue (GALT). Toxicities from the conditioning regimen and immune-mediated injury to SLO supportive cells contribute to acute GVHD by disrupting T cell trafficking, activation, and self-tolerance mechanisms^42–45^. Promptly restoring the integrity of the SLO would be expected to reduce inappropriate T cell activation and mitigate GVHD.

Second, myeloid cells, predominantly macrophages (Adgre1+C1qa+C1qb+Csf1r+), within a GVHD target organ, appear to send potent local immunosuppressive signals into the microenvironment. Macrophages are widely recognized as required for γMSC immunomodulatory activity^46^; our data extend this observation to a specific anatomic and clinical context and suggest an anti-inflammatory signaling pathway. By enhancing the function of these myeloid cells, we may be able to further promote a balanced immune response and improve patient outcomes. In our mouse model we observe a delayed GVHD in γMSC treated mice; one possibility is that the interactions between myeloid and T cells are maintained through a feedforward loop sustained by autocrine myeloid signaling. Lgals9 is a plausible candidate driver: myeloid Lgals9 interactions with myeloid CD44 and CD45 were increased in γMSC treated mice, Lgals9 is an immunosuppressive ligand previously implicated in γMSC mediated suppression^47,48^ and Lgals9 is known to upregulate its own expression in target cells^49^. Lgals9 is known to drive feedforward loops in T regulatory cells^37^, tumor-associated macrophages^50^ and acute myeloid leukemia cells^51^. This mechanism offers a scientific basis for the observation that the γMSC effect is sustained well past the residence of viable γMSC.

An alternative idea is that γMSC-expressed IDO1 generates kynurenine, which is known to bind with the intracellular aryl hydrocarbon receptor (AHR), inducing a tolerogenic phenotype in dendritic cells^52^ and M2 polarization in macrophages^53^. Kynurenine-AHR induces expression of IDO1, which generates more kynurenine, creating a feedforward loop^54^. Efferocytosis of dead γMSC has also been suggested as a mechanism of immune modulation^55^. Efferocytosis stimulates a macrophage M2 phenotype and induces IDO1 expression^54^.

Third, suppression of T cell proliferation and skewing of differentiation (determined by surface antigens) do not seem to play a role in vivo. Given that proliferation and effector differentiation are related but separable processes^56^, conceivably activation of effector mechanisms is damped while proliferation proceeds unabated. Our differential interaction strength heatmap from the colon showing reduced T cell transcriptional response to signaling could suggest T cell hyporesponsiveness at this timepoint (Fig 4B).

Our data are consistent with previous reports demonstrating that the infusion of γMSC delays GVHD and mortality without completely preventing GVHD^57^. Similarly, our study demonstrated that γMSC delayed the GVHD from day 13 to 24, suggesting the role of γMSC in the immune modulation. Furthermore, our data investigates the underlying mechanism of γMSC-mediated changes in tissue-specific inflammatory responses and T cell modulation in SLO and target organs. Our data highlight the need to further investigate the repeated γMSC dosing and timing to completely prevent GVHD.

There are limitations to our study. First, the lack of T cells from Peyer’s patches for analysis only allowed us to surmise reduced T cell activation. While finding few T cells just 3 days after HCT is not unexpected, our future work will, in part, focus on technology to obtain T cells from Peyer’s patches and mesenchymal lymph nodes for comprehensive analyses to directly demonstrate the effect of γMSC. Secondly, our findings regarding the crosstalk between macrophages and T cells contribute to the immune regulation of T cells through anti-inflammatory signaling in the colon, as revealed by transcriptomic analysis, which is critically important. Indeed, unsupervised analysis of transcriptomic data may be the best experimental approach for these studies. However, more studies in the wet laboratory are required to fully elucidate this mechanism and determine its contribution to the overarching mechanism by which γMSCs mitigate GVHD. Third, in the single-cell analysis data, the data was generated from one pooled sample per group. Consequently, the findings should be considered as hypothesis-generating and require further validation with biological replicates. Fourth, CD4⁺ T cells were not recovered in sufficient numbers for analysis in any of the tissues in the scRNA-seq dataset. Finally, we have the ever-present challenge of studying human γMSCs in a murine model. Murine MSCs do not recapitulate all mechanisms of human γMSCs; thus, we use the clinically relevant cell. However, we may not observe signaling pathways if proteins do not exhibit across species reactivity.

We have identified mechanisms of immune modulation that have not been apparent from in vitro experiments. This underscores the complexity of γMSC mechanisms of action and suggests that systems-focused experimental designs, best performed in vivo, are critical for understanding the multifaceted overarching mechanism of γMSC.

## Acknowledgements

We gratefully acknowledge the Emory Biomedical Research Center’s Histology and Pathology Labs for preparation, immunostaining, and imaging of the histology sections; the Flow Cytometry Core of the Pediatric Research Alliance for provision of resources; and the Emory Division of Animal Resources for veterinary services.

## Author Contributions

SS planned and performed experiments, interpreted data, and wrote the manuscript; VA and CH performed experiments and data analysis; MB and SS performed the sequencing experiment; EMF and EMH oversaw the entire project, interpreted data, planned experiments, edited and approved the manuscript.

## Data availability

scRNASeq data have been submitted to NCBI’s Gene Expression Omnibus (GEO) and are accessible through the GEO accession number and will be provided on request. The data is controlled access and would be opened once the manuscript is accepted and published.

