## Supplementary figure for "Interferon γ activated MSC delay acute GVHD through myeloid cell reprogramming and target tissue suppression in vivo"

A

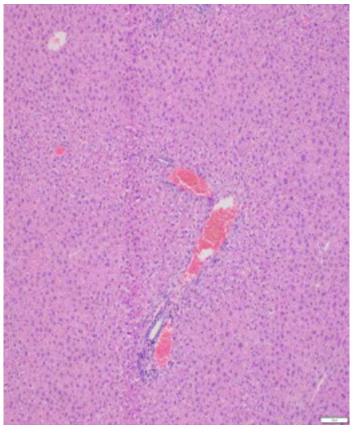

Healthy

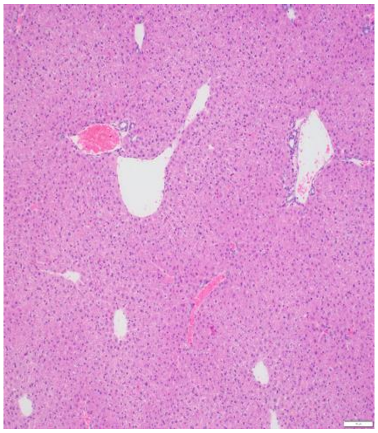

D7 Syngeneic HCT

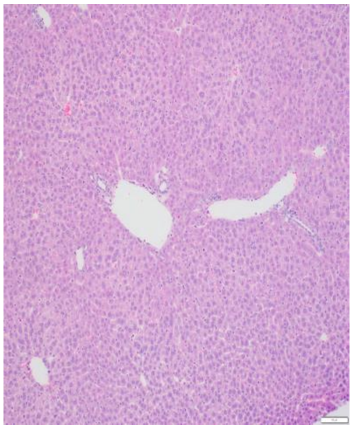

D7 Allo **γ**MSC HCT

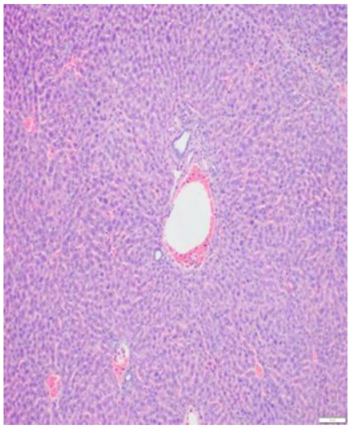

D7 Allogenic HCT

B

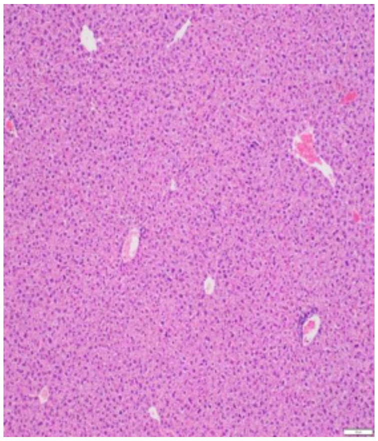

D14 Syngeneic HCT

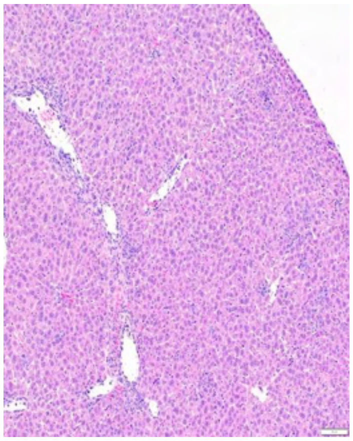

D14 Allo **γ**MSC HCT

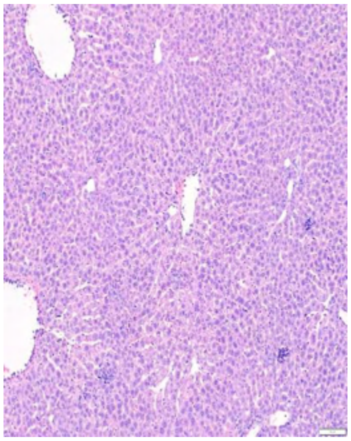

D14 Allogenic HCT

**Supplemental Figure S1. Histological analysis of liver after allogeneic HCT with γMSCs infusion. (**A) H&E staining of liver tissue on day +7 post transplant, Scale Bar = 100um (B) H&E staining of liver tissue on day +14 post transplant, Scale Bar = 100um

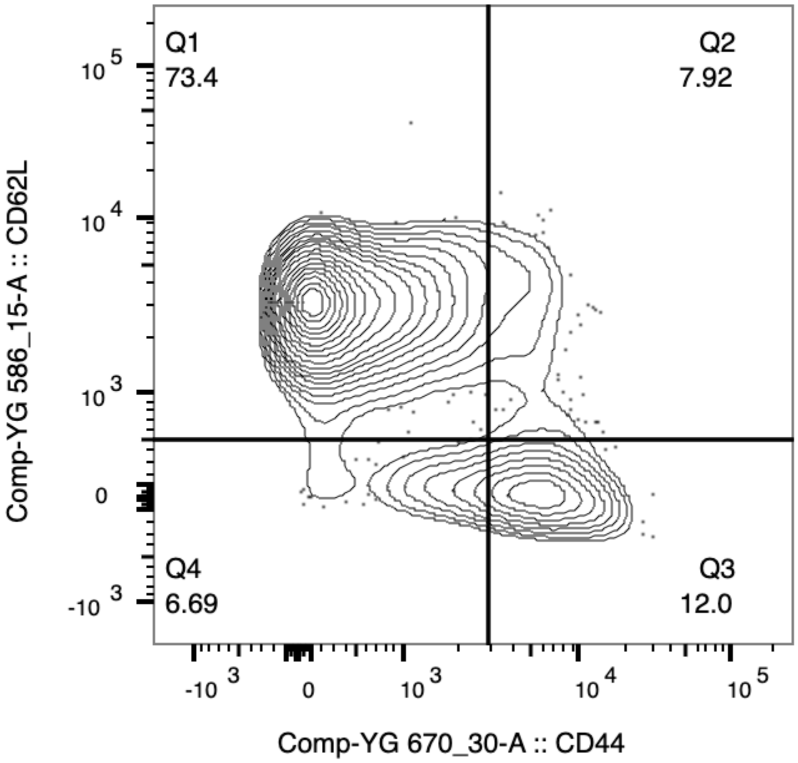


**Supplemental Figure 2. Contour plot of T cells isolated from 4-5 weeks old B6 donors.** Representative plots showing the expression of CD44 and CD62L on pre-gated CD3+T cells

A

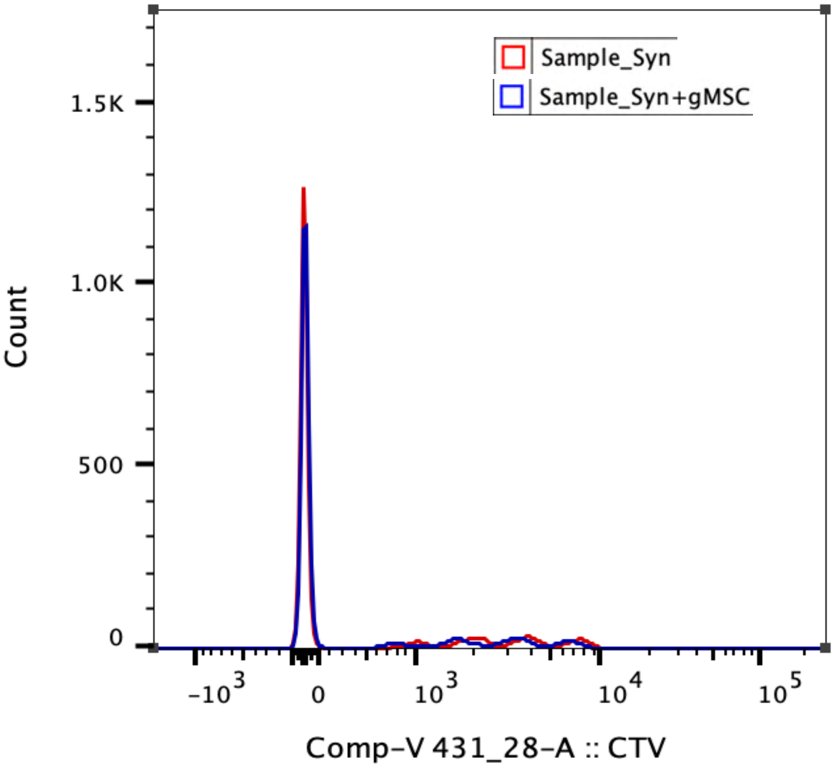



**Supplemental Figure 3.** CTV Proliferation histogram analysis for syngenic transplantation of spleen at D+3 post transplant with and without **γ**MSC (n= 8 mice/ group). Data are representative of two independent experiments

A

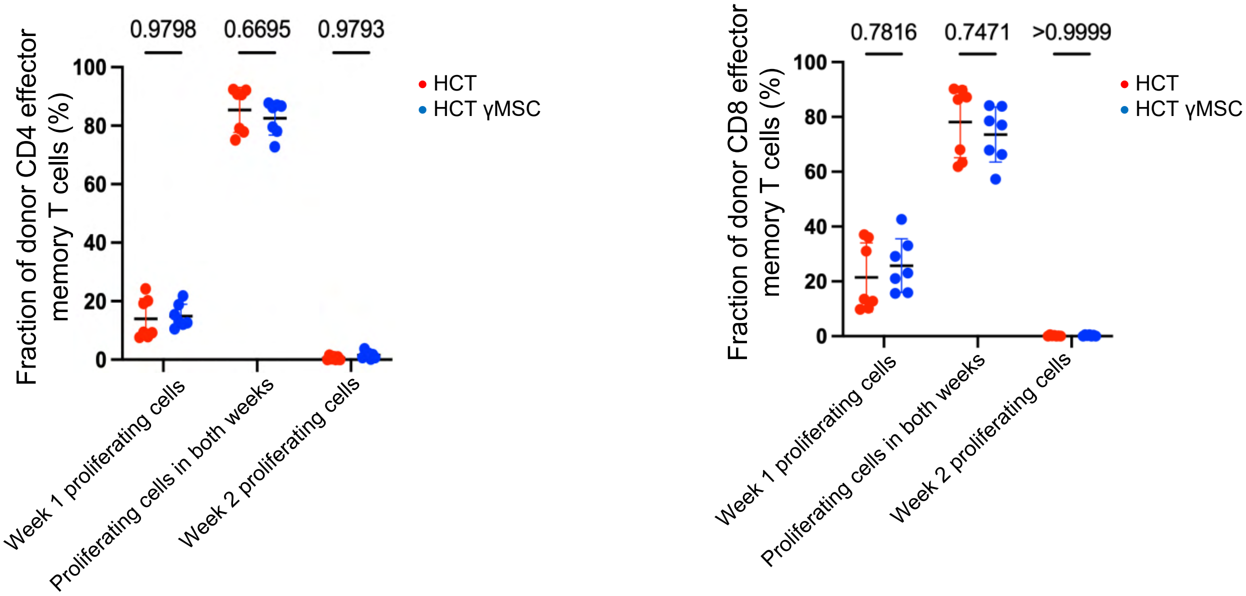


B

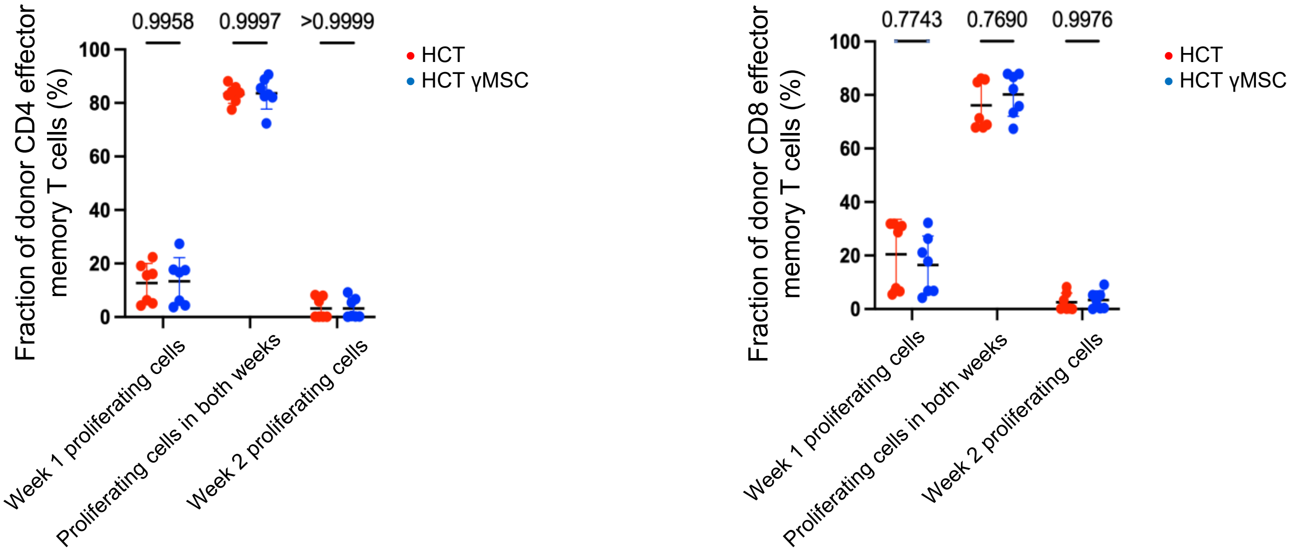


**Supplemental Figure 4. T cell differentiation and proliferation analysis of liver and colon at D14 post-HCT** (A) Distribution of EdU and BrdU labeling patterns of donor CD4+ and CD8+ effector memory T cells isolated from liver at D+14 post-HCT with and without **γ**MSC infusion (B) Distribution of EdU and BrdU labeling patterns of donor CD4+ and CD8+ effector memory T cells isolated from colon at D+14 post-HCT with and without **γ**MSC. ((n = 7 mice/group). Each dot represents an individual mouse. Mice received EdU in drinking water during first week (week 1 proliferating cells) and BrdU in drinking water in second week (week 2 proliferating cells). Blue dots represent HCT **γ**MSC group and red dots represent HCT group. Data are representative of two independent experiments and are presented as mean ± SD. Data are tested using two-way ANOVA followed by Šídák’s multiple-comparisons test ; ns= not statistically significant ($P \geq 0.05$))

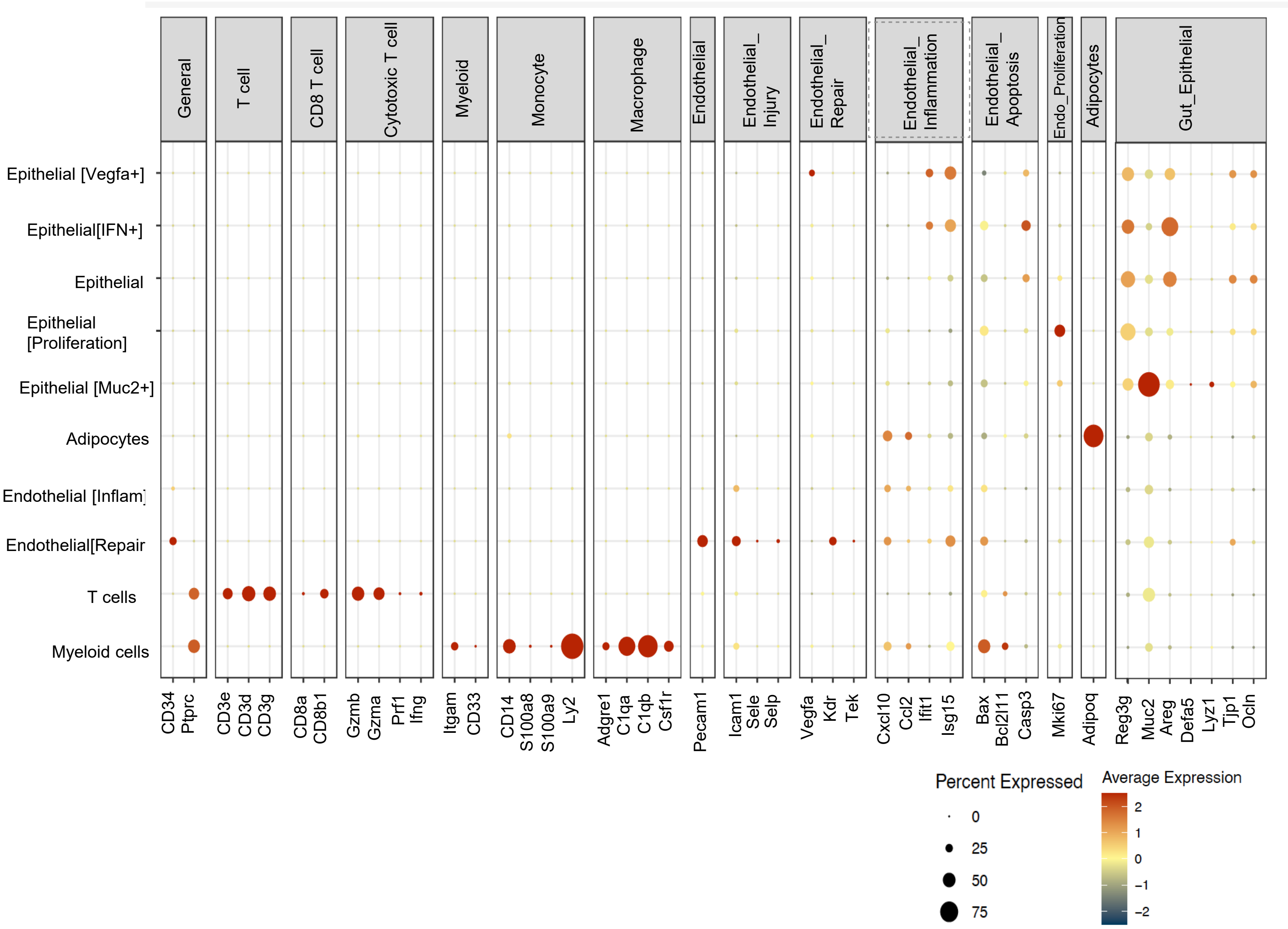



**Supplemental Figure 5. Cell type-specific marker genes of PP and colon**. Dot plot showing expression of different cell type-specific marker genes, used to annotate the cell types of PP at D3 post-HCT and colon at D10 post-HCT. Size of dots indicates percentage of cells in each cell cluster expressing the marker gene; color represents averaged scaled expression levels. Myeloid cells, T cells and adipocytes, which are mainly from colon samples at D10 post-HCT while epithelial cells and endothelial cells are contributed by both PP at D3 post-HCT and from colon at D10 post-HCT

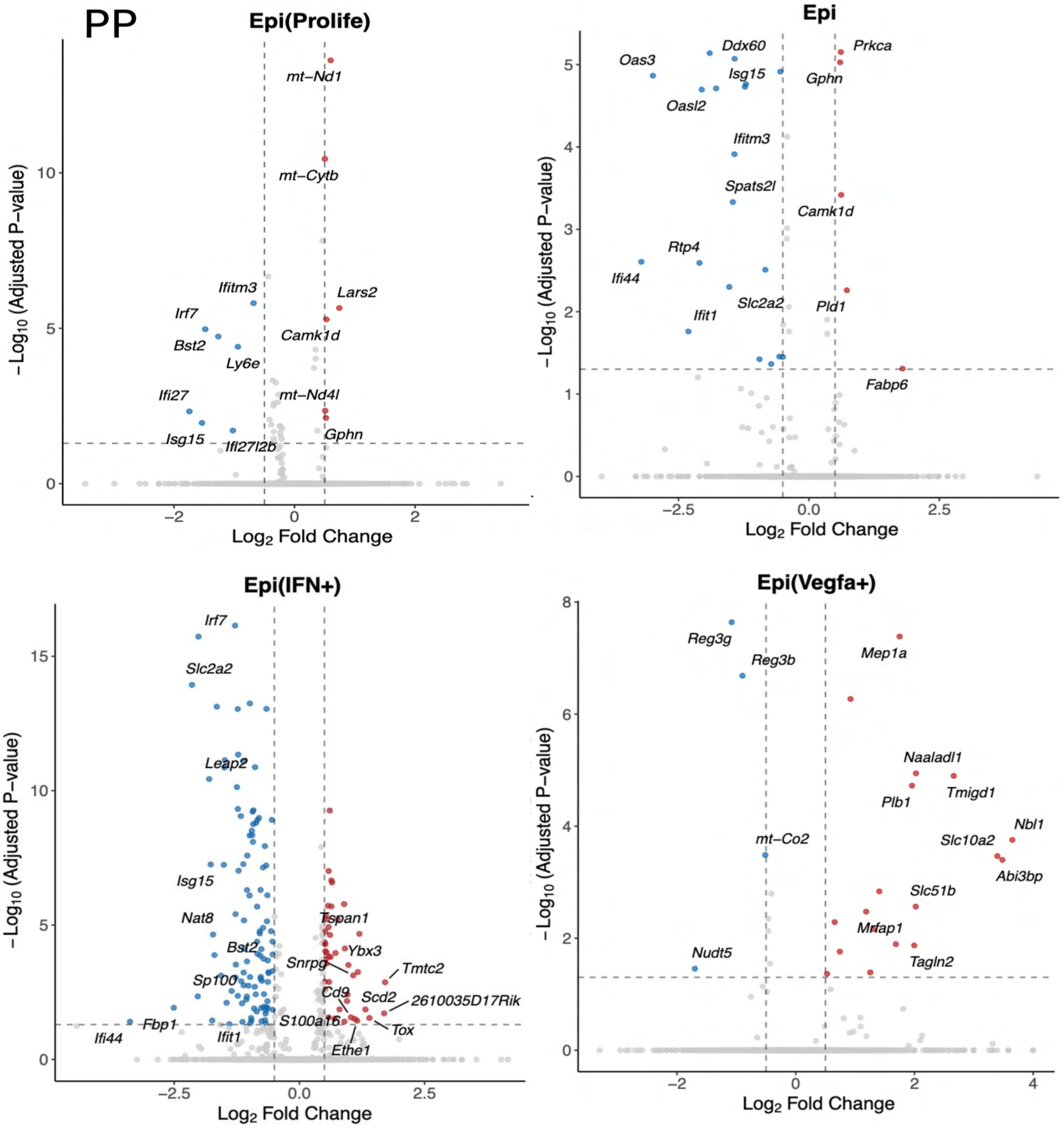



**Supplemental Figure 6:** Volcano plot showing the genes that are differentially expressed (red dot indicates genes that are upregulated in **γ**MSCs infused mice, blue dot indicates genes that are downregulated in **γ**MSCs infused mice) in PP (P values were adjusted for multiple testing with the Bonferroni method across all genes. Genes with Bonferroni-adjusted $P < 0.05$ and $|log2FC| | ≥ 0.25$ were considered differentially expressed, as marked by the dashed lines in the volcano plots)

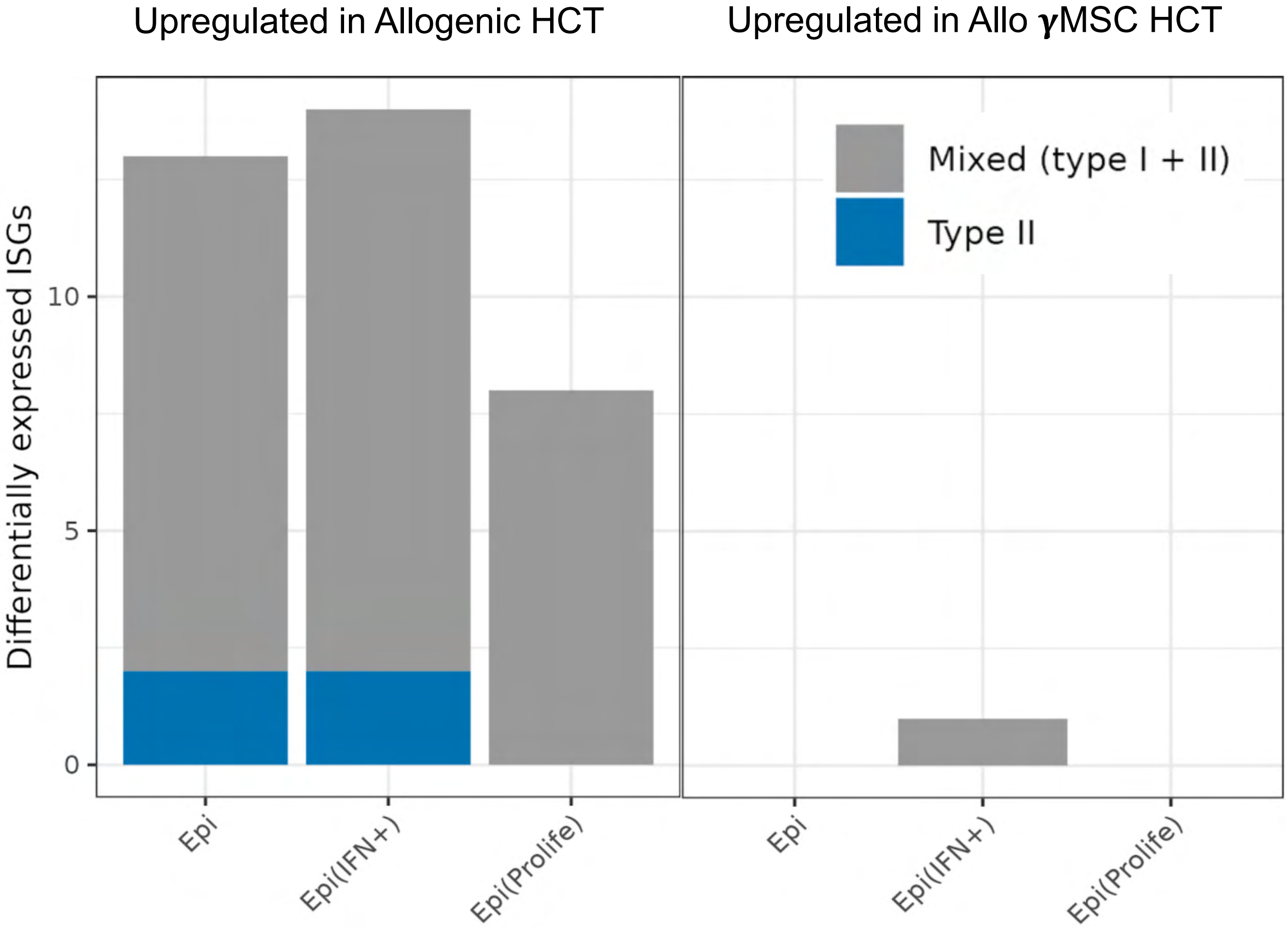


**Supplemental Figure 7:** Bar plot showing the IFN ISG genes that are differentially expressed in PP (grey bar indicates differentially expressed ISG that are both type I and type II IFN ISG, blue bar indicates differentially expressed ISG that are type II IFN)

A

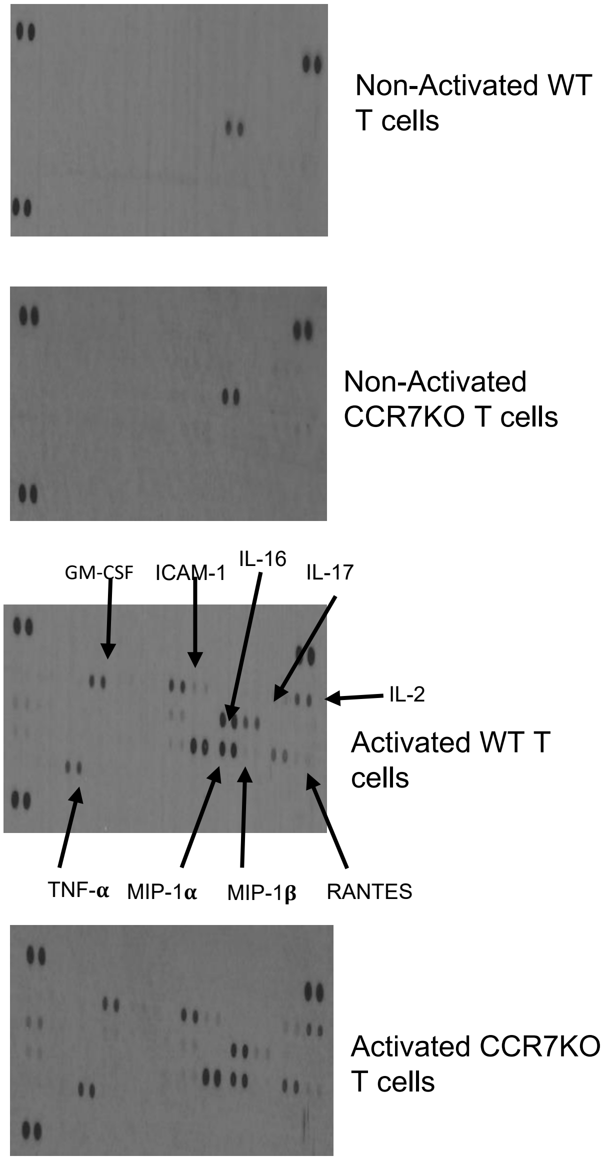


B

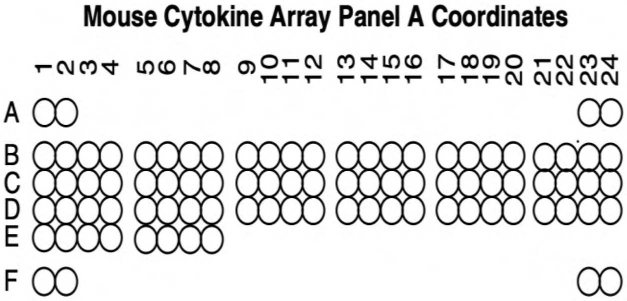


C

| Coordinate | Target/Control |
| --- | --- |
| A1, A2 | Reference Spot |
| A23, A24 | Reference Spot |
| B1, B2 | BLC |
| B3, B4 | C5/C5a |
| B5, B6 | G-CSF |
| B7, B8 | GM-CSF |
| B9, B10 | I-309 |
| B11, B12 | Eotaxin |
| B13, B14 | ICAM-1 |
| B15, B16 | IFN-γ |
| B17, B18 | IL-1α |
| B19, B20 | IL-1β |
| B21, B22 | IL-1ra |
| B23, B24 | IL-2 |
| C1, C2 | IL-3 |
| C3, C4 | IL-4 |
| C5, C6 | IL-5 |
| C7, C8 | IL-6 |
| C9, C10 | IL-7 |
| C11, C12 | IL-10 |
| C13, C14 | IL-13 |
| C15, C16 | IL-12 p70 |
| C17, C18 | IL-16 |
| C19, C20 | IL-17 |
| C21, C22 | IL-23 |
| C23, C24 | IL-27 |

| Coordinate | Target/Control |
| --- | --- |
| D1, D2 | IP-10 |
| D3, D4 | I-TAC |
| D5, D6 | KC |
| D7, D8 | M-CSF |
| D9, D10 | JE |
| D11, D12 | MCP-5 |
| D13, D14 | MIG |
| D15, D16 | MIP-1α |
| D17, D18 | MIP-1β |
| D19, D20 | MIP-2 |
| D21, D22 | RANTES |
| D23, D24 | SDF-1 |
| E1, E2 | TARC |
| E3, E4 | TIMP-1 |
| E5, E6 | TNF-α |
| E7, E8 | TREM-1 |
| F1, F2 | Reference Spot |
| F23, F24 | PBS (Negative Control) |

D

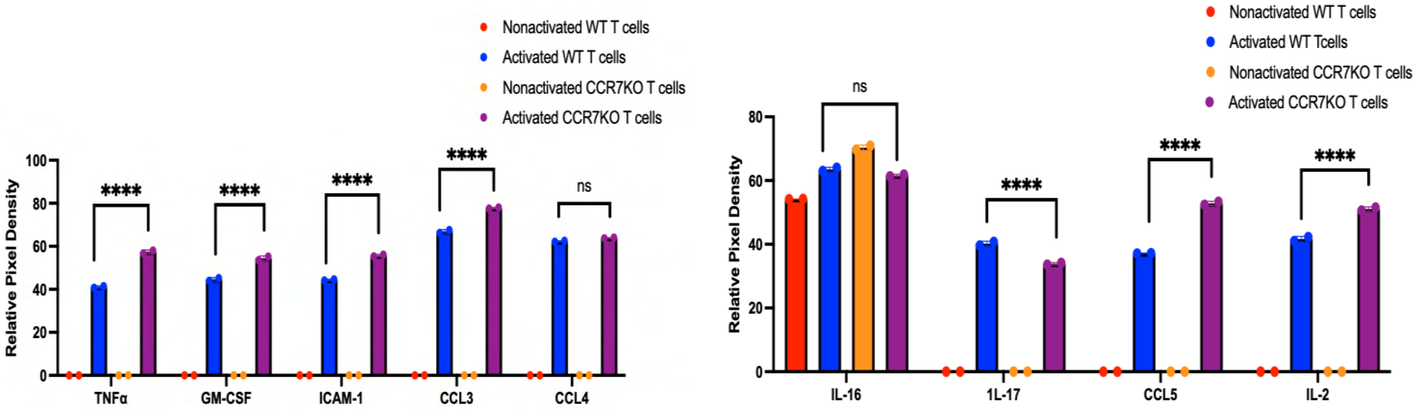


**Supplemental Figure 8. Mouse T cell chemokine array**. (A) Protein arrays of non-activated and activated WT and CCR7KO T CM. Arrays shown are representative of 2 independent experiments (B) diagram of coordinates for individual spots (C) key to identify chemokines (D) Relative pixel density of selected chemokine spots from the array in panel A., Multiple comparisons, two away ANOVA, $p<0.0001$

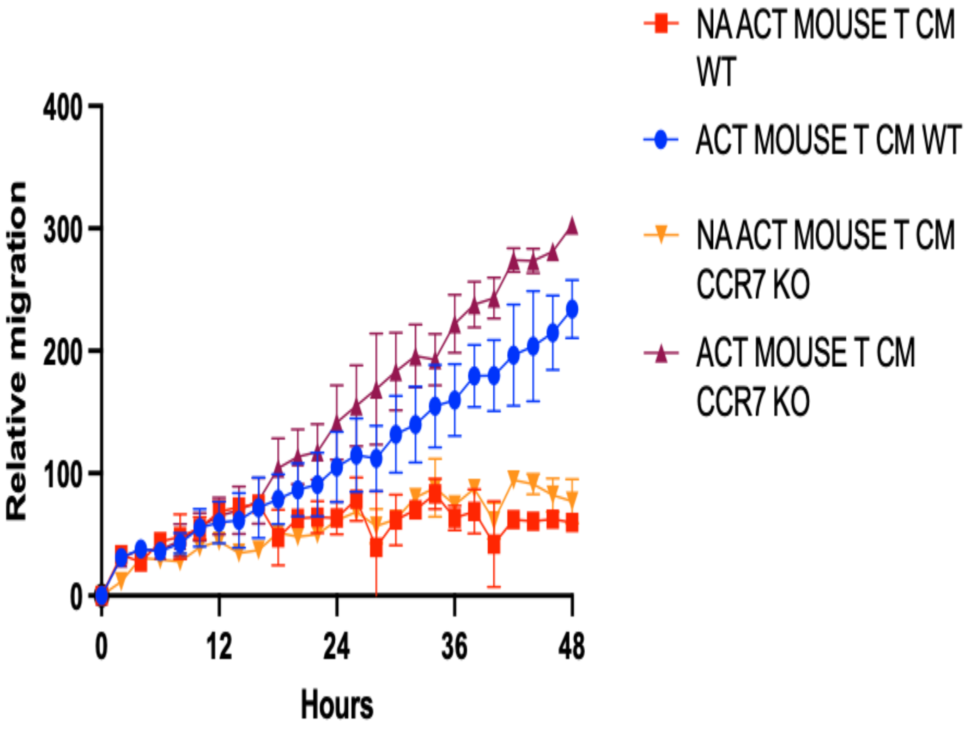


**Supplemental Figure 9. γMSCs respond to chemokines and inflammatory factors of T cells.** Relative migration of γMSCs toward resting WT or CCR7KO T cell CM or activated WT T or CCR7KO T cell CM (n=4, three replicates)

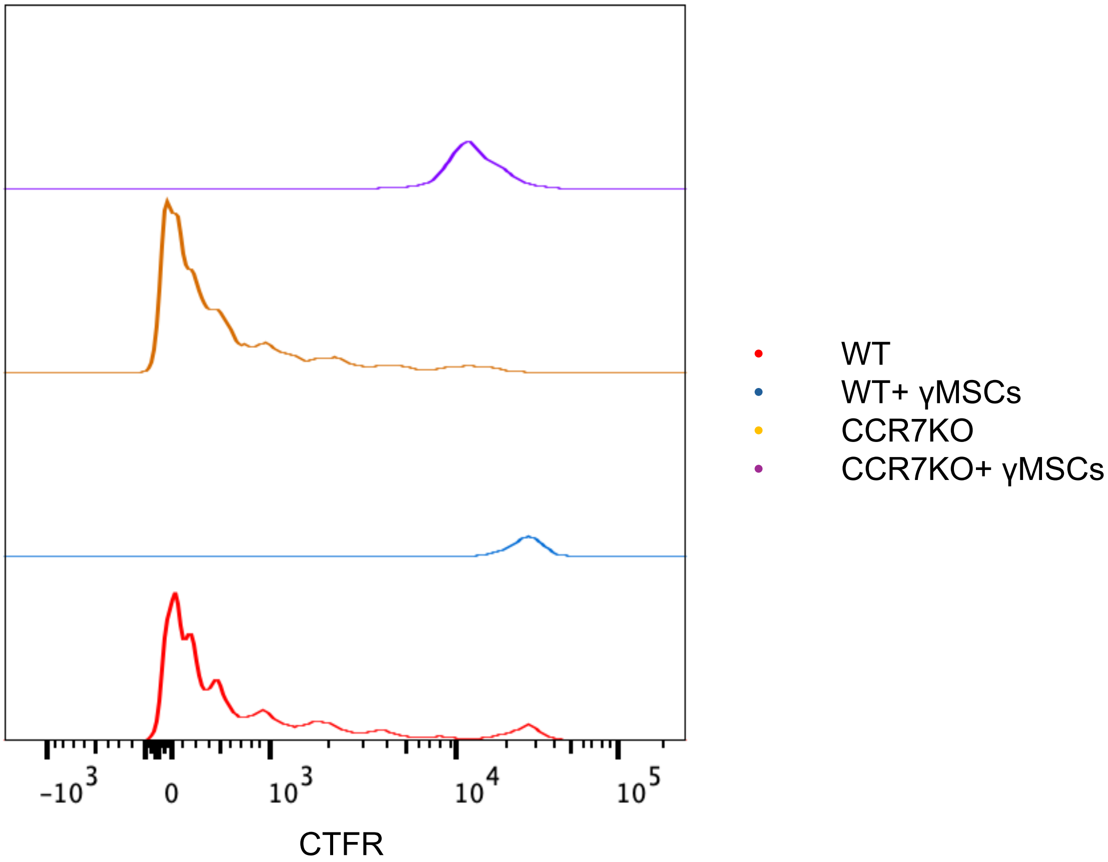



**Supplemental Figure 10. Histogram of T cell proliferation stained with Cell Trace Far Red.** T cells were isolated from spleen of WT B6 and CCR7KO BL6 mice and incubated in a transwell system with and without **γ**MSCs (n=4)
